# Tuning-free blind tip reconstruction for noisy atomic force microscopy images

**DOI:** 10.64898/2026.12.18.775404

**Authors:** Yasuhiro Matsunaga, Shunsuke Shiga, Noriyuki Kodera, Ryota Maejima, Kazuyuki Nakamura

## Abstract

In atomic force microscopy, finite tip size distorts images through morphological dilation: blunt tips broaden features, while split tips create a ghost image beside each object. Blind tip reconstruction estimates the tip shape directly from measured images, but noise causes direct fitting to overfit random fluctuations and produce an overly sharp tip. Existing methods limit this overfitting with a threshold or regularization weight whose best value varies across datasets and cannot be checked without the true tip. We propose masked blind tip reconstruction, which requires no such tuning parameter. In each image, a small subset of pixels is masked, and a candidate tip predicts their heights from the unmasked pixels by morphological erosion and dilation. Because a masked pixel is excluded from its own prediction, overly sharp tips give poor predictions, allowing tip estimation without regularization. Across 60 synthetic single-tip conditions under five noise models, mean root-mean-square surface errors were 0.54 nm for our method, 0.74 nm for differentiable reconstruction, and 1.08 nm for Villarrubia’s original algorithm. Our method also outperformed both baselines under scan-line correlated noise and resolved a synthetic double tip. On high-speed atomic force microscopy movies of actin filaments and particles on mica, it reduced relative ghost heights from 0.29 to 0.12 and from 0.51 to 0.09. We also analyze when masking broadens sharp apices on smooth features and how peak heights flag this effect. Requiring no tuning, the method makes blind tip reconstruction easier to apply to experimental images.

## 1. Introduction

Atomic force microscopy (AFM) records surface height by scanning a sharp probe tip over a specimen [1]. Because a real tip has finite width, its flanks can touch an elevated feature before the apex reaches it. A blunt tip therefore broadens features in the image, while a damaged or contaminated tip with a split apex can add a displaced ghost image beside each object. In the rigid-contact model, the measured image is the morphological dilation of the surface by the tip [2, 3, 4]. For noise-free images under this model, morphological erosion with the true tip recovers the surface at points of contact and gives an upper bound on the height elsewhere [3, 4]. Knowing the tip shape is therefore needed to recover accurate feature dimensions from AFM images.

Blind tip reconstruction (BTR) estimates the tip shape directly from measured images without a separate calibration standard [4]. Villarrubia’s algorithm, which we call original BTR, starts from a flat tip and iteratively carves away regions that are incompatible with the images. On noise-free data, this procedure gives an upper bound on the tip shape, and how closely it approaches the true tip depends on the sharpness of the imaged features [4, 5]. When noise is present, random height fluctuations resemble narrow surface features and cause the algorithm to carve an artificially sharp, needle-like tip. The tip estimate thus overfits the measurement noise [6].

Existing BTR methods control noise overfitting with a user-selected parameter. Original BTR ignores height differences smaller than a chosen threshold [4]. Proposed criteria for choosing this threshold include changes in tip profile area [5], the slope of tip volume versus threshold [7], the derivative of the root-mean-square difference from the zero-threshold profile [8], and noise-statistics criteria for Tian-type regularization [9]. Differentiable BTR instead minimizes the mean-squared opening error by gradient descent and adds weight decay *λ* to discourage excessive sharpening [6]. In both methods, the reconstructed tip depends strongly on the chosen parameter (Fig. A.1). Because the true tip shape is unknown in real experiments, neither the threshold nor λ can be checked directly against the tip error.

This parameter dependence arises because an all-pixel opening error cannot separate accurate tip shape from noise overfitting. A single-pixel needle reproduces any image identically, noise included, so an unrealistically sharp tip can drive the all-pixel residual to zero. The reason is that each pixel’s noisy measurement is used to reconstruct that very pixel. To break this circularity, we mask a small subset of pixels and evaluate each candidate tip by how well it predicts those masked heights from the surrounding unmasked measurements. Because a real tip is wider than one pixel, neighboring pixels constrain the surface beneath a masked pixel. An overly sharp tip loses this lateral constraint and overpredicts the masked height, whereas an overly blunt tip flattens features and underpredicts it. At the same time, a masked pixel’s own noise is excluded from the input and cannot be copied into its prediction. This idea follows self-supervised denoising frameworks that train without clean targets, including Noise2Noise (using a second noisy observation of the same scene) [10] and Noise2Void and Noise2Self (predicting masked pixels within a single image) [11, 12]. Similar self-supervised strategies have recently been applied to AFM denoising using trace and retrace scans [13]. Instead of restoring the image itself, we apply masked prediction to the physical dilation model of AFM to estimate the tip shape directly: for each candidate tip, morphological erosion reconstructs the surface from the unmasked pixels and dilation predicts the masked heights, with no neural network involved.

We call this method masked BTR. It uses the masked prediction error both to estimate the tip and to stop optimization automatically, without requiring a dataset-specific noise threshold or regularization weight. We compare masked BTR with original BTR and differentiable BTR on synthetic benchmarks covering five noise models, scan-line correlated noise, and a double tip. High-speed AFM (HS-AFM) enables direct visualization of biomolecular dynamics [14, 15]. We also apply all three methods to two experimental HS-AFM movies showing double-tip ghost images of actin filaments and particles on mica. In addition, we analyze when masking broadens sharp tip apices on smooth features and describe a simple peak-height check for experimental data. Because it requires only the images and the tip grid size, masked BTR can be applied directly to experimental AFM datasets.

## 2. Methods

### 2.1. Image formation and blind tip reconstruction

An AFM image *I*(*x, y*) records the height of the tip apex at first contact as the probe scans across lateral coordinates (*x, y*). Let *S* (*x, y*) be the height of the sample surface above the substrate (*z* = 0). We represent the tip shape by *P*(*u, v*) ≤ 0 with its apex at zero (max_*u,v*_ *P*(*u, v*) = 0), where −*P*(*u, v*) is the height of the tip surface above its apex at lateral offset (*u, v*). In this convention, the image is the grayscale morphological dilation of the surface by the tip [3, 4]:

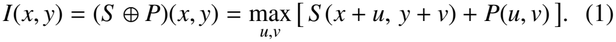

For an image formed by Eq. (1), morphological erosion with the true tip gives the tightest upper bound on the surface consistent with *I*,

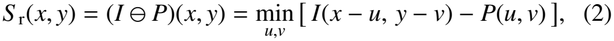

which equals the true surface height wherever the tip makes contact. Note that Refs. [4, 6] reflect *P* laterally through the origin (*P*(*u, v*) ↦ *P*(−*u*, −*v*)), reversing the signs of (*u, v*) in Eqs. (1) and (2).

Erosion followed by dilation defines the morphological opening, *I* ∘*P* = (*I* ⊖ *P*) ⊕ *P*. Opening satisfies *I* ∘ *P* ≤ *I* everywhere and leaves any noise-free image formed by *P* unchanged (*I* ∘ *P* = *I* whenever *I* = *S* ⊕ *P*). In this noise-free model, if the apex passes over the highest point of the surface, erosion with the true tip also preserves the maximum height (max *S* _r_ = max *I*). By contrast, an overly wide tip cuts down narrow peaks during erosion. On experimental images, a drop in peak height much larger than the noise level therefore provides a simple warning sign that the estimated tip may be biased toward a wider apex.

Original BTR uses the opening identity *I* ∘ *P* = *I* to iteratively refine an upper bound on *P* [4]. In noisy images, however, this identity no longer holds even for the true tip, whereas an ideal point tip (*P*(0, 0) = 0 and *P* = −∞ elsewhere) reproduces any image, including pure noise. Original BTR therefore ignores height differences below a chosen threshold during refinement [4, 7]. Differentiable BTR [6] instead minimizes the all-pixel mean-squared opening residual over *N* frames,

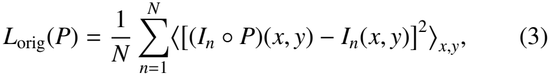

by gradient descent with the AdamW optimizer [16], where ⟨·⟩_*x,y*_ denotes the mean over all pixels. At each step, decoupled weight decay λ pulls *P* toward the flat tip *P* = 0. The rules used to set the threshold and λ in our comparisons are described in Section 2.4.

### 2.2. Masked-pixel loss

In Eq. (3), the opening at (*x, y*) is computed from a neighborhood that includes *I*(*x, y*) itself, allowing a narrow tip to copy each pixel’s noise directly into its own reconstruction. To break this self-copying path, we mask a small subset of pixels *M*, compute the opening from the remaining unmasked pixels, and evaluate the prediction error only on *M*. Single-pixel masking relies on the assumption that measurement noise is independent between neighboring pixels. Under this assumption, unmasked neighbors carry no information about the noise at a masked pixel, so sharpening the tip cannot predict that noise. When noise is correlated between adjacent pixels, as can occur along the fast-scan axis in AFM, neighboring measurements share noise with the masked pixel and this assumption breaks down. In such cases, masking several adjacent pixels together along the scan line would naturally be expected to exclude correlated neighbors, and we test this idea in Section 3.2.

Figure 1a illustrates this prediction test along a single scan line. Scanning the true tip across the surface gives the measured image (step 1), from which one pixel is masked out (step 2, open circle). Downward-pointing copies of a candidate tip are then placed with their apices at every unmasked pixel, and erosion gives the reconstructed surface as the highest profile lying below all of them (step 3, gray). Scanning the same candidate tip over this reconstructed surface produces a predicted profile by dilation (step 4, colored curve), whose height at the masked position (star) is compared with the measured value. Both the overly sharp candidate (upper row) and the true tip (lower row) reproduce every unmasked measurement. However, the flanks of the overly sharp tip rise too steeply to bound the surface beneath the gap, so its prediction rises well above the measurement. An overly blunt tip, by contrast, flattens narrow features and underpredicts their heights, whereas the true tip constrains the surface across the gap and matches the measured value.

**Figure 1:**
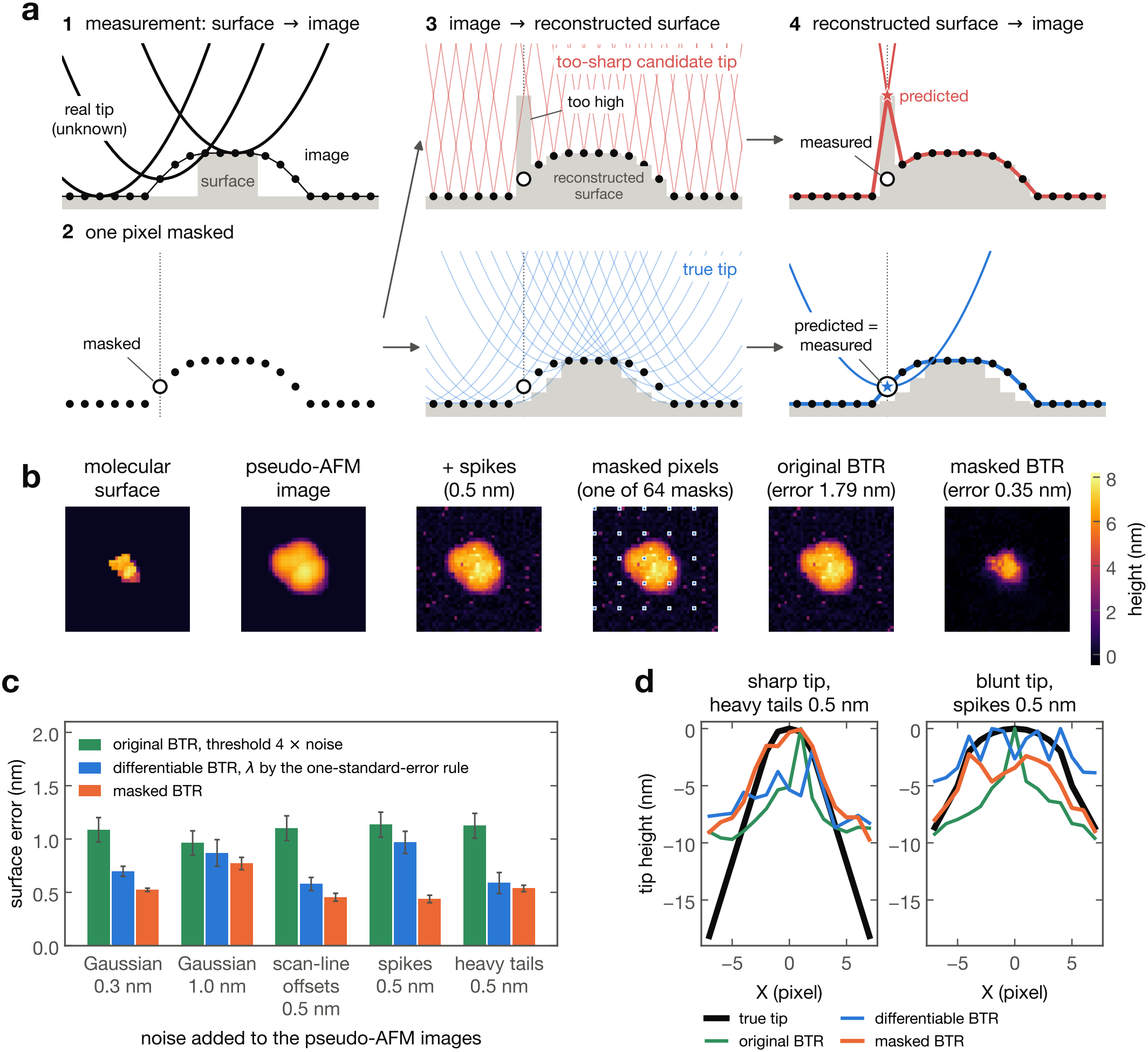
Principle of masked BTR and performance on the 60-condition synthetic benchmark. (a) Step-by-step prediction along one scan line: scanning produces the measured image (step 1), one pixel is masked out (step 2, open circle), erosion reconstructs the surface (gray) from the remaining measurements (dots, step 3), and dilation with the same candidate tip predicts the masked height (star, step 4). In steps 3 and 4, an overly sharp candidate tip (upper row) overpredicts the masked height, whereas the true tip (lower row) predicts it accurately. (b) Example benchmark condition (PDB 3A5I, blunt tip, spikes with σ = 0.5 nm): ground-truth molecular surface, noise-free pseudo-AFM image, noisy image, one of the 64 deterministic 8 × 8 masks (white squares), and surfaces reconstructed from the noisy image by original BTR (threshold 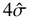) and masked BTR. Surface errors in parentheses were evaluated separately on noise-free images over all 20 frames (Section 2.5). (c) Reconstructed surface error across the five noise settings (mean ± standard error over 12 conditions per setting). (d) Cross-sections of the true and estimated tips for one sharp-tip condition (PDB 1SMP, heavy tails with σ = 0.5 nm) and one blunt-tip condition (PDB 1GGG, spikes with σ = 0.5 nm), each chosen at the median masked BTR tip error (rank 15 of 30) for that tip shape. After lateral alignment, all cross-sections follow the row through the true apex, so an estimated peak lying slightly outside that row sits below zero.

To ignore masked pixels during erosion, we construct the masked image 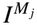 for a mask *M*_*j*_ by replacing the heights at (*x, y*) ∈ *M*_*j*_ with *c* = max *I* − min *P* + 1 nm for the current finite tip array *P*. Because *P ≤* 0, every unmasked term in Eq. (2) is at most max *I* − min *P*, whereas every masked term is at least *c*. The minimum therefore always comes from an unmasked pixel whenever the tip footprint contains at least one. Dilating back by *P* then gives 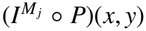 at (*x, y*) ∈ *M*_*j*_, the height predicted from surrounding unmasked pixels alone.

At each gradient step, eight masks *M*_1_, …, *M*_8_ are applied separately to the same frame *I*. Pooling their residuals and subtracting the common mean gives the masked-pixel loss:

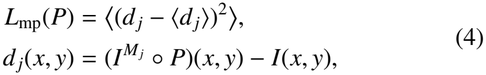

where both averages run over all masked positions ( *j, x, y*) with (*x, y*) ∈ *M*_*j*_. Even on a flat substrate, taking minima and maxima over noisy neighbors produces a nonzero mean residual that depends on tip width. Subtracting ⟨*d*_*j*_⟩ removes this uniform vertical offset and prevents the optimizer from changing tip width only to reduce the mean shift.

The masks are defined on a regular 8 × 8 pixel grid so that reconstruction is deterministic without random seeds. Each mask selects one pixel at a fixed offset (*a, b*) ∈ {0, …, 7}^2^ in every 8 × 8 block, forming 64 non-overlapping masks that cover every pixel once. Each update uses the eight column offsets *b* ∈ {0, …, 7} at a single row offset *a*, advancing *a* cyclically after each frame while keeping the frame order fixed across epochs. Because eight row groups cycle across a fixed list of *N* frames, each individual frame is evaluated with 8/ gcd(*N*, 8) row groups over fitting (two for the 20- and 100-frame datasets, four for the 34-frame actin movie, and one for the 224-frame mica movie). To check sensitivity to this layout, we also tested 4 × 4, 16 × 16, and 32 × 32 grids. In addition, we tested two random layouts redrawn at every step: one random pixel per 8 × 8 block, and independent masking with probability 1/64. When noise is correlated along the fast-scan axis, adjacent pixels can no longer be treated as independent of the target pixel. To test whether single-pixel masking remains sufficient in this setting, we compared *w* = 0 against wider masks that exclude *w* additional pixels on each side of every target along its scan line in 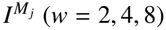. In all cases, Eq. (4) was evaluated only at the original targets in *M*_*j*_. Unless stated otherwise, *w* = 0.

### 2.3. Optimization and early stopping

Masked BTR uses the same differentiable-morphology optimization framework as differentiable BTR [6], minimizing Eq. (4) by gradient descent without any regularization penalty.

Starting from a flat tip (*P* = 0), *P* is updated once per frame with AdamW at zero weight decay (λ = 0), which is equivalent to Adam [17]. After each update, *P* is clamped to *P* ≤ 0 and shifted laterally so that its center of mass lies at the center of the grid [6]. Because Adam scales parameter steps by the learning rate, we set the learning rate to 0.01 *h*, where *h* is the median across frames of each frame’s maximum pixel height. This choice makes optimization independent of the length unit (for example, nanometers versus angstroms).

Training stops automatically from the masked-pixel loss itself. The training loss is averaged over successive five-epoch intervals and smoothed with a three-point moving average (spanning 15 epochs). Optimization stops after six consecutive evaluations (30 epochs) without a new minimum in the smoothed loss, returning the tip saved at the center of the lowest-loss window with its apex shifted to zero (max *P* = 0). These stopping settings were fixed on the synthetic benchmark and kept unchanged across all datasets.

### 2.4. Baseline methods

Both baseline methods were run without using the true tip or true noise level.

Original BTR was implemented from Villarrubia’s published C routines [4], with boundary handling enabled near image edges and iteration over all frames until convergence. Input frames were rotated by 180^∘^ so that the estimated tip follows the convention of Eq. (1). Following the recommendation of 3–5 times the root-mean-square (RMS) noise [4], the threshold was set to 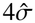, where 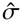 was estimated directly from the images using a median-based adaptation of Immerkær’s 3 × 3 Laplacian filter [18]:

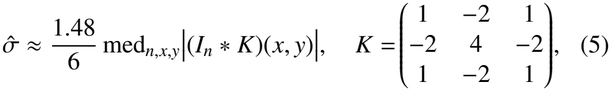

with *I*_*n*_ * *K* denoting the two-dimensional convolution of frame *n* with *K*. Convolving with *K* suppresses smooth height variations and multiplies the standard deviation of white noise by six. Taking the median absolute response (med) over all valid pixels across all frames limits the influence of molecular edges and isolated spikes, and the factor 1.48 converts the Gaussian median absolute deviation to standard deviation.

Differentiable BTR [6] was run using the one-standard-error rule as implemented in ColabBTR. Following the ColabBTR defaults, heights were expressed in angstroms with an AdamW learning rate of 0.1 Å (0.01 nm), and five logarithmically spaced values λ ∈ [10^−4^, 10^−1^] were evaluated by five-fold cross-validation for 100 epochs per fold. The standard error was computed as the sample standard deviation across folds divided by 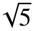, and linear interpolation selected the largest λ whose mean validation loss lay within one standard error of the minimum. The final tip was then fitted to all frames at that λ using 1000 epochs on synthetic datasets and approximately 20 000 gradient updates on experimental movies.

Before evaluation, the apex of every estimated tip was shifted to zero (max *P* = 0), because adding a constant to *P* shifts every reconstructed surface by the same constant.

### 2.5. Synthetic benchmarks

For the 60-condition single-tip benchmark, coarse-grained Cα structures of three proteins (PDB entries 3A5I [19], 1GGG [20], and 1SMP [21]) were each placed on a flat substrate in 20 random orientations. Molecular surfaces were rendered on a 5× finer grid and downsampled by taking the maximum within each pixel of a 40 × 40 grid (1 nm per pixel). Two conical tips with spherical apices were defined on a 15 × 15 pixel grid: a sharp tip (2 nm apex radius, 0.3 rad half-cone angle) and a blunt tip (5 nm apex radius, 0.5 rad half-cone angle). Noise-free images were generated by exact dilation (Eq. (1)), and zero-mean noise was added under five settings without subsequent flattening. The first two settings used Gaussian white noise at σ = 0.3 and 1.0 nm. The remaining three, each scaled to σ = 0.5 nm, modeled scan-line offsets, spikes, and heavy tails. Scan-line offsets imitate horizontal stripes caused by line-to-line height jumps by adding a common Gaussian offset to each scan line together with pixelwise white noise of equal variance. The spike model combines white noise with random spikes on 3% of pixels carrying 75% of the total variance, and the heavy-tailed model draws noise from a Student’s *t* distribution with three degrees of freedom. Combining three proteins, two tips, five noise settings, and two random seeds produced 60 conditions of 20 frames each.

To test masked BTR when the neighbor-independence assumption is violated by scan-line noise correlation, we generated 24 additional synthetic conditions (three proteins, two tips, two seeds, and σ = 0.3 or 0.6 nm) using a first-order autoregressive process along the fast-scan axis. Its one-pixel lag correlation was set to ρ = 0.74, exceeding the correlations measured on our two experimental HS-AFM movies (0.42 for actin filaments and 0.34 for particles on mica, Section 2.6). Double-tip reconstruction against a known tip was tested on the first 100 of the 576 synthetic frames distributed with ColabBTR (data/double_tip), based on the simulation in Ref. [6] (30 × 30 pixels at 1.5 nm per pixel, Gaussian noise with σ = 0.3 nm). Its 14 × 14 tip array pads the 14 × 10 tip of Ref. [6] with two rows on each side at the minimum tip height.

Although each tip was estimated from noisy images, accuracy on synthetic data was evaluated by eroding the corresponding noise-free images with both the estimated tip and the true tip (Eq. (2)) and computing the RMS difference between the two reconstructions. This surface error is zero for the true tip and isolates surface distortion caused by tip estimation error. Because lateral shifts of a tip cancel out in the opening *I* ∘ *P*, the tip is determined only up to a lateral translation that shifts the reconstructed surface *I* ⊖ *P* as a whole. We therefore allowed one common integer shift per dataset (up to five pixels along each axis) to minimize the RMS difference across all frames, excluding a five-pixel border from the reference.

### 2.6. Experimental HS-AFM data

We analyzed two experimental HS-AFM movies exhibiting double-tip ghost images, both recorded with a sample-scanning HS-AFM at 100 × 100 pixels using the forward (trace) scan channel. The first movie shows actin filaments on mica over a 250 × 250 nm area (2.5 nm per pixel) at 0.35 s per frame (2.9 frames/s). Of its 1358 frames, we analyzed frames 346–379 (34 frames), during which the sample stage remained stationary and a parallel ghost image appeared beside each filament. The second movie shows unidentified round particles (likely impurities) on mica over a 200 × 200 nm area (2.0 nm per pixel) at 0.30 s per frame (3.3 frames/s), and all 224 frames were used. Each particle carried a ghost image 25–30 nm (13–15 pixels) to its right along the fast-scan axis.

Before tip estimation, each raw frame was flattened in two steps without spatial smoothing. First, a plane fitted to the bare substrate by random sample consensus (RANSAC) [22] was subtracted. Second, for every scan line containing at least 15 substrate pixels, the median substrate height of that line was subtracted. Remaining lines used offsets estimated from adjacent lines when available and were otherwise left unchanged. Fast-scan noise correlation in each movie was estimated from differences between successive frames, excluding regions with detectable motion.

For tip estimation, *P* was represented on a 19 × 19 pixel grid for the actin movie and on a rectangular 15 × 41 pixel grid for the mica movie to span the 25–30 nm ghost offset. On the actin movie, scan-line profiles were aligned at the filament peak and averaged within each frame, where the ghost forms a secondary peak 10 nm (4 pixels) to the right. Residual ghost strength was defined as the height difference between +10 nm and −10 nm divided by the filament peak height, averaged over all 34 frames. On the mica movie, residual ghost strength was quantified in each frame from the maximum height 20–34 nm (10–17 pixels) to the right of the tallest pixel on the same scan line, divided by that peak height. Only the portion of the interval inside the frame was used, and frames where the entire interval lay outside were omitted. This yielded 219 eligible frames before correction and 220, 192, and 199 frames after original, differentiable, and masked BTR, respectively. To assess particle peak heights on mica, we computed the median of the frame maxima over the first 40 frames. We also tracked paired particle–ghost instances throughout the movie and compared 3 × 3 averaged peak heights of the same particles before and after reconstruction (Appendix A.3). A particle appearing across multiple frames could contribute more than one pair.

### 2.7. Implementation

Original BTR was implemented in NumPy and ran on CPU in about 1 s per threshold setting. Differentiable BTR and masked BTR were implemented in PyTorch in double precision using automatic differentiation of morphological dilation and erosion, and were run on an NVIDIA RTX A6000 GPU. On the synthetic benchmark, masked BTR took 165–495 epochs (a few minutes per condition). Masked BTR, the one-standard-error cross-validation routine, and the frame-flattening procedure are available as open-source software (https://github.com/matsunagalab/ColabBTR).

## 3. Results

### 3.1. Synthetic single-tip benchmark

Figure 1b shows one example from the synthetic single-tip benchmark (blunt tip with sparse spikes), and Table 1 summarizes performance across all 60 conditions. Without user-tuned parameters, masked BTR reconstructed the surface with a mean error of 0.54 ± 0.02 nm (mean ± standard error), compared with 0.74 ± 0.05 nm for differentiable BTR and 1.08 ± 0.05 nm for original BTR. Masked BTR achieved a lower surface error than differentiable BTR in 42 of 60 conditions and a lower error than original BTR in 53 of 60, stopping automatically after an average of 276 epochs.

**Table 1:** Performance of the three BTR methods across all synthetic and experimental datasets, each run without ground-truth tips or known noise levels. Synthetic benchmarks report the error of the reconstructed surface (RMS difference in nm between noise-free images eroded by the estimated and true tips, shown as mean ± standard error across conditions). For actin filaments, values report the mean relative ghost height across 34 frames, measured as the left–right height difference 10 nm from the filament peak divided by the peak height (0.29 before tip correction). For particles on mica, values report the mean ghost-to-particle height ratio over eligible frames (0.51 before tip correction, Section 2.6).

| Dataset | Metric | Original BTR<br>threshold 4σ̂ | Differentiable BTR<br>one-standard-error rule | Masked BTR<br>no weight decay |
|---|---|---|---|---|
| 60 synthetic conditions | surface error (nm) | 1.08 ± 0.05 | 0.74 ± 0.05 | 0.54 ± 0.02 |
| 24 correlated-noise conditions | surface error (nm) | 1.13 ± 0.08 | 0.53 ± 0.04 | 0.36 ± 0.01 |
| Synthetic double tip | surface error (nm) | 1.98 | 0.22 | 0.13 |
| Actin filaments (HS-AFM) | relative ghost height | 0.30 | 0.18 | 0.12 |
| Particles on mica (HS-AFM) | ghost / particle height | 0.60 | 0.28 | 0.09 |

Across the 60 conditions, the one-standard-error rule selected λ between 6×10^−4^ and 9×10^−3^ (median 2×10^−3^). Grouped by noise setting (Fig. 1c), masked BTR gave the lowest mean surface error in all five groups. Differentiable BTR came closest under heavy-tailed Student’s *t* noise (0.59 vs. 0.54 nm) and performed worst under sparse spikes (0.97 vs. 0.44 nm), whereas original BTR gave errors between 0.96 and 1.13 nm across all five groups. In the representative tip cross-sections (Fig. 1d), the masked BTR profile for the sharp tip followed the true tip closely near the apex while diverging along the lower flanks. In the blunt-tip example, the highest point of the masked BTR estimate lay slightly outside the row passing through the true apex, so the section shown sits just below zero at its peak. Replacing the deterministic 8 × 8 mask grid with any of the five alternative mask layouts in Section 2.2 changed the mean surface error under Gaussian noise by less than 0.05 nm at both noise levels.

### 3.2. Double-tip artifact and scan-line correlated noise

On the synthetic double-tip benchmark (Fig. 2a,b), masked BTR resolved both tip peaks and the narrow valley between them, yielding a surface error of 0.13 nm and suppressing the ghost image. Differentiable BTR (λ = 3 × 10^−4^ from the one-standard-error rule) also recovered both peaks with an error of 0.22 nm. Original BTR, however, returned a single broad peak that left a clear ghost image and gave a surface error of 1.98 nm, worse than eroding with a flat 14 × 14 tip (*P* = 0, 1.33 nm, Fig. A.1d).

**Figure 2:**
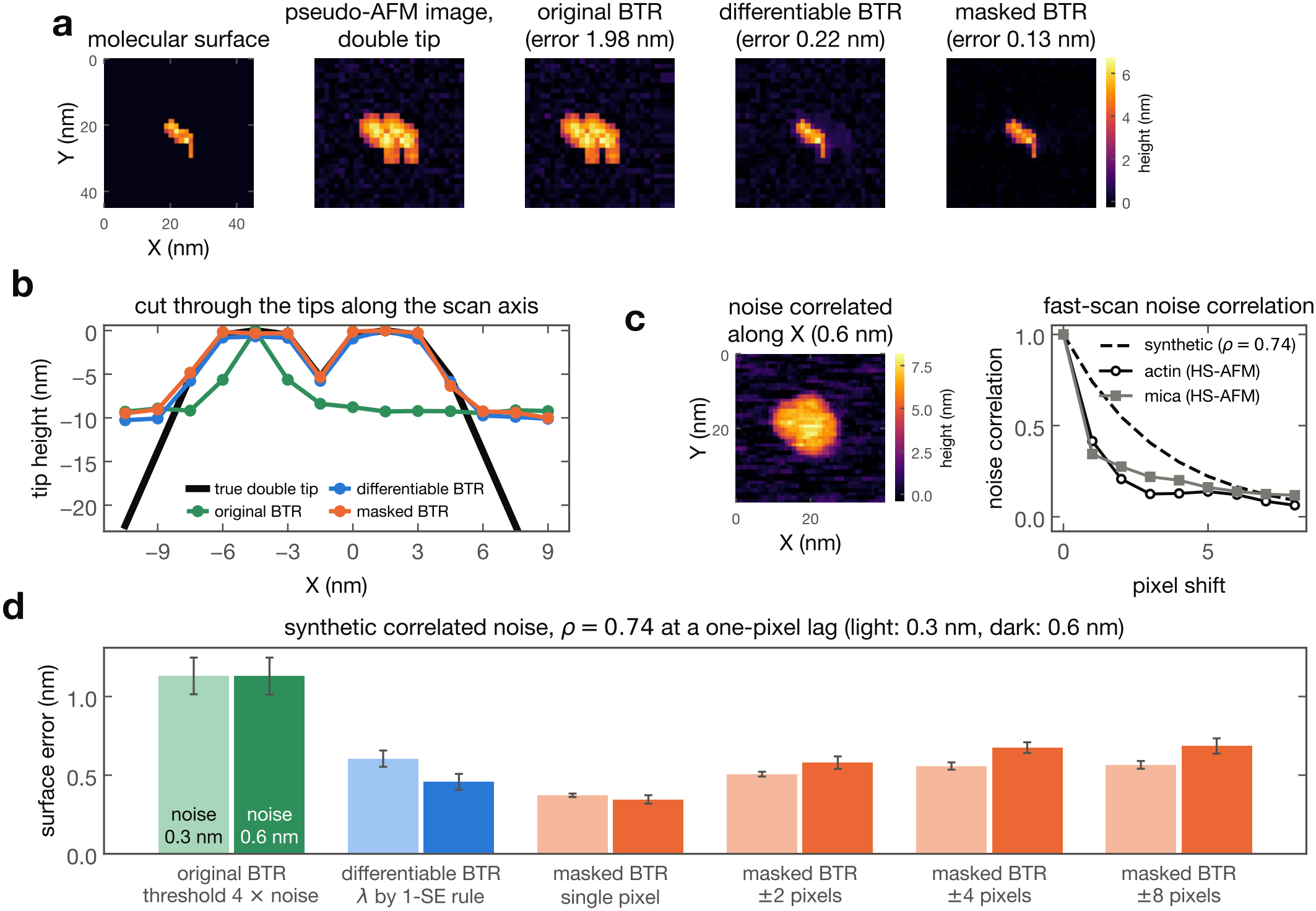
Double-tip reconstruction and scan-line correlated noise. (a) Example molecular surface, its noisy double-tip pseudo-AFM image, and surfaces reconstructed from that noisy image. Surface errors in parentheses were evaluated separately on noise-free images over all 100 frames (Section 2.5). (b) Cross-sections of the true and estimated tips along the scan axis. (c) Example synthetic image with autoregressive scan-line noise (σ = 0.6 nm, left) and fast-scan noise correlation curves for the autoregressive model (ρ = 0.74) and stationary regions of the two HS-AFM movies (right). (d) Mean surface error ± standard error over 12 conditions at each noise level (light bars for 0.3 nm and dark bars for 0.6 nm). For the ±4 and ±8 pixel masks, adjacent masked intervals overlap along the 8-pixel grid, masking an average of 38.5 of 40 pixels per selected scan line at ±4 and the entire line at ±8. 1-SE denotes the one-standard-error rule.

In the two experimental HS-AFM movies, substrate noise showed a one-pixel lag correlation along the fast-scan axis of 0.42 for actin and 0.34 for mica particles (Fig. 2c). Because correlated noise violates the neighbor-independence assumption of single-pixel masking, we tested stronger correlation on 24 synthetic conditions with autoregressive scan-line noise at ρ = 0.74, comparing single-pixel masking (*w* = 0) against widened scan-line masks (*w* = 2, 4, 8, Section 2.2). Standard single-pixel masking (*w* = 0) gave a mean surface error of 0.36 ± 0.01 nm, compared with 0.53 ± 0.04 nm for differentiable BTR and 1.13 ± 0.08 nm for original BTR (Fig. 2d). Masking 2, 4, or 8 additional neighbors on each side to exclude correlated pixels raised the mean error to 0.54, 0.62, and 0.63 nm, respectively, and single-pixel masking gave the lowest error among the four mask widths in 23 of the 24 conditions.

### 3.3. Experimental HS-AFM movie of actin filaments

In the actin HS-AFM movie, a fainter parallel ghost image runs about 10 nm to the right of each filament (Fig. 3a,c). Both masked BTR and differentiable BTR (λ = 3 × 10^−3^) estimated a double-peaked tip with a secondary peak about 10 nm to the left of the main apex (Fig. 3b). This left–right reversal follows directly from Eq. (1): a secondary peak at a negative offset (*u* < 0) contacts a feature at *x*_0_ when the main apex is displaced to the right (*x* = *x*_0_ − *u*), creating a rightward ghost image. Eroding the movie with either tip narrowed the filaments and removed the rightward ghost shoulder in the scan-line profile (Fig. 3c,d), whereas original BTR returned a single sharp peak and left the profile nearly unchanged.

**Figure 3:**
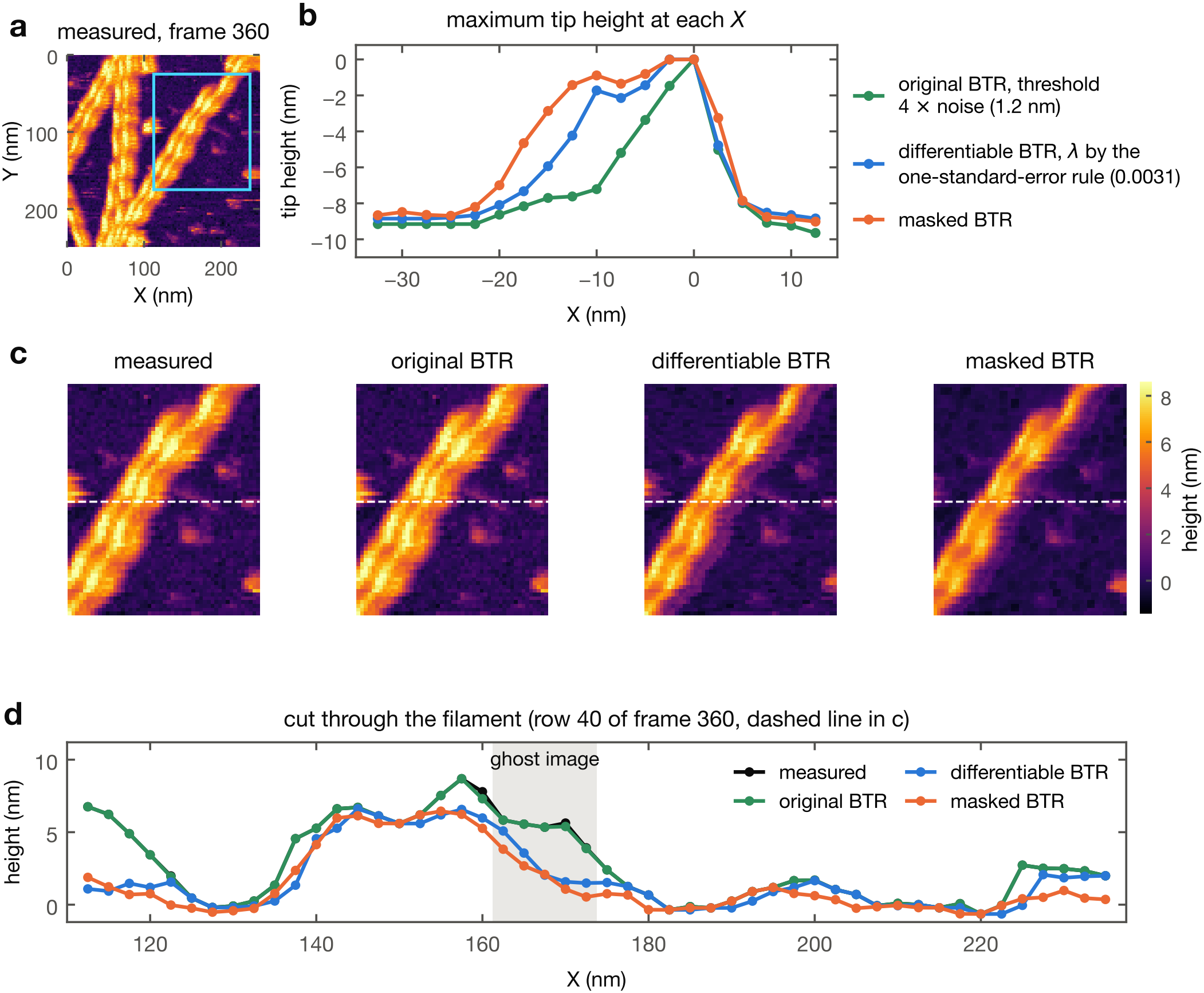
Application to an experimental HS-AFM movie of actin filaments on mica. (a) Full-frame trace image (frame 360), where the cyan box marks the region enlarged in (c). (b) Maximum tip height over the slow-scan direction at each fast-scan position *X*. Tips estimated from frames 346–379 were aligned laterally to the masked BTR tip, whose main apex lies at *X* = 0. (c) Enlarged view of the boxed filament as measured and after erosion with each estimated tip. Panels (a) and (c) share the height scale shown on the right. (d) Height profile along the scan line marked by the dashed line in (c), where the gray band marks the ghost image.

Measured as the left–right height difference 10 nm from the filament peak divided by the peak height (Section 2.6, Table 1), the relative ghost height was 0.29 before correction. Masked BTR reduced it to 0.12 and differentiable BTR to 0.18, compared with 0.30 for original BTR (standard error 0.01 across the 34 frames). Excluding image borders, the median frame maximum also dropped from 10.1 nm as measured to 8.2 nm with masked BTR, 8.7 nm with differentiable BTR, and 9.7 nm with original BTR. For both double-peaked tips, this height reduction exceeded the estimated noise level of 0.3 nm, indicating some broadening near the apex (Section 2.1).

### 3.4. Experimental HS-AFM movie of particles on mica

In the second HS-AFM movie, isolated particles on mica each carried a ghost image 25–30 nm to the right (Fig. 4a,c). Consistent with the same left–right reversal in Eq. (1), masked BTR recovered a second tip peak about 24 nm to the left of the main apex (Fig. 4b). Erosion reduced the mean ghost-to-particle height ratio from 0.51 to 0.09 with masked BTR and to 0.28 with differentiable BTR (λ = 5 × 10^−4^), whereas original BTR returned a single peak and gave a ratio of 0.60 (Fig. 4c–e). Restricting the average to the 180 frames eligible for all four measurements gave nearly identical ratios (0.51 before correction, 0.10 for masked, 0.28 for differentiable, and 0.59 for original BTR). Across all six mask layouts tested in Section 2.2, the ghost ratio stayed within 0.08–0.11 and the median frame maximum over the first 40 frames stayed within 3.0–3.1 nm.

**Figure 4:**
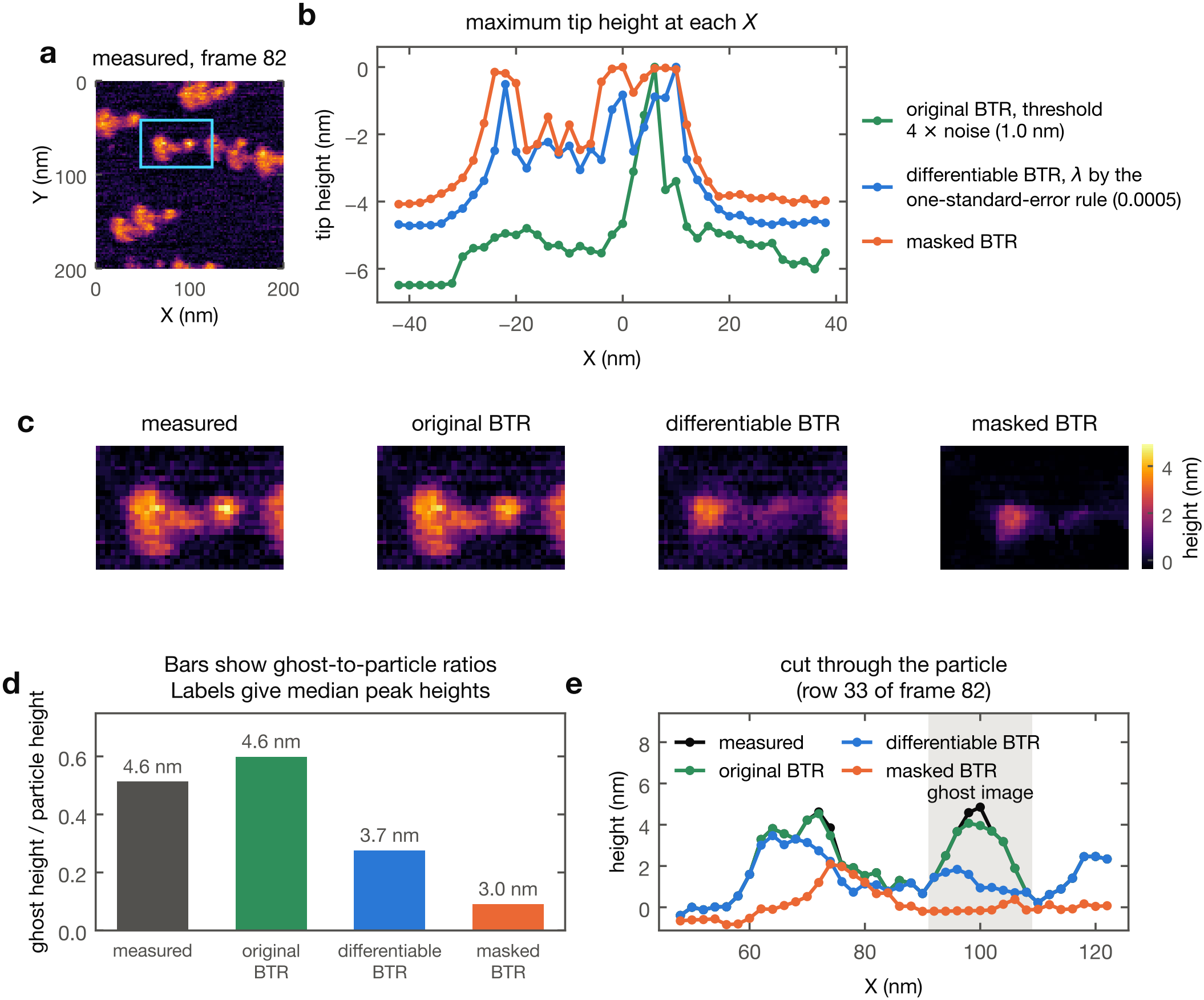
Application to an experimental HS-AFM movie of unidentified particles on mica. (a) Full-frame trace image (frame 82), where the cyan box marks the particle and ghost image shown in (c). (b) Maximum tip height over the slow-scan direction at each fast-scan position *X*, aligned laterally to the masked BTR tip whose main apex lies at *X* = 0. (c) Enlarged view of the boxed particle and its rightward ghost image before correction and after erosion with each estimated tip, shifted to remove the lateral offset of each tip apex. Panels (a) and (c) share the height scale shown on the right. (d) Mean ghost-to-particle height ratio over eligible frames (Section 2.6), with labels showing the median of the frame maxima over the first 40 frames. (e) Height profile through the particle and ghost image in (c) (row 33 of frame 82), where the gray band marks the ghost image.

As in the actin movie, we also checked whether ghost removal lowered the reconstructed particle heights. Over the first 40 frames, the median frame maximum fell from 4.6 nm before correction to 3.0 nm after masked BTR (Fig. 4d). Spatial 3 × 3 averaging of the raw frames gave 4.0 nm, indicating that roughly 0.6 nm of the raw peak height came from single-pixel noise maxima. Comparing 206 paired particle–ghost instances across 162 frames after alignment and 3 × 3 averaging (Appendix A.3), masked BTR retained a median of 60% of the measured particle peak height, compared with 83% for differentiable BTR and 100% for original BTR.

## 4. Discussion

Masked BTR estimates the AFM tip shape without choosing a noise threshold, regularization weight, or fixed epoch count for each dataset. Across all synthetic benchmarks it gave lower surface errors than original BTR and differentiable BTR run with the parameter-selection procedures in Section 2.4, and on both experimental HS-AFM movies it strongly reduced double-tip ghost images. Compared with differentiable BTR [6], masked BTR keeps the same forward dilation model, tip height-map representation, and gradient-based optimization framework, replacing the all-pixel residual with the masked-pixel prediction error (along with zero weight decay, height-scaled step size, and loss-based stopping). Because each masked pixel is excluded from its own morphological opening, excessive tip sharpening raises the prediction error on noisy data, allowing the same objective to guide both tip estimation and automatic stopping.

Compared with the two baselines, this removes a difficult tuning step. In differentiable BTR, the weight decay λ that minimized tip error did not always minimize surface error (Fig. A.1a,b), and neither error is observable in real experiments without a reference tip. Selecting λ by five-fold cross-validation over five candidate values required 25 trial fits before the final run and still gave larger errors under sparse spikes (0.97 vs. 0.44 nm). Original BTR is fast and gives an upper bound on the tip shape without noise [4], but its threshold acts as a uniform height cutoff that could not resolve the synthetic double tip at any threshold tested (Fig. A.1d). Masked BTR requires only a single optimization run and no parameter grid.

When noise is correlated along scan lines, widening the mask excludes nearby pixels that share noise with the target pixel, but it also removes the adjacent measurements that constrain the surface height beneath the gap. Even at a one-pixel lag correlation of ρ = 0.74, mean surface error increased monotonically with mask width, and single-pixel masking (*w* = 0) gave the lowest error in 23 of 24 conditions (Fig. 2d). For these images, preserving local geometric constraints outweighed excluding correlated neighbor noise.

The main limitation of masked BTR is a tendency to broaden sharp tip apices. Once a target pixel is masked, an ideal point tip cannot predict its height at all. A real tip with a single-pixel apex can still constrain the gap through its flanks or a second peak, but if the flanks are steep, neighboring pixels leave room for a spurious upward spike beneath the masked pixel (Fig. 1a). A wider apex suppresses such spikes, at the cost of smoothing narrow features of the sample. Indeed, on the synthetic double-tip benchmark, masked BTR resolved both peaks but broadened them so that 10 pixels lay within 0.35 nm of the maximum, compared with 2 for the true tip (Fig. 2b). To test how sample smoothness governs this bias, we compared the true tip against a candidate widened by one pixel on each side using noise-free scans of the synthetic protein surfaces (Appendix A.2, Table A.3). On the original surfaces and after 3 × 3 averaging, the true tip gave the lower masked loss, whereas smoothing the surfaces over 5 × 5 or 9 × 9 pixels reversed the result in favor of the wider tip.

This trade-off was clearest on the mica particle movie, where masked BTR suppressed the ghost image most strongly (0.51 to 0.09) but also lowered particle peaks the most (Fig. 4d,e). Even after 3 × 3 averaging to reduce single-pixel noise peaks, reconstructed particles retained a median of 60% of their measured height with masked BTR, compared with 83% with differentiable BTR. Without independent height measurements, it is not possible to determine exactly how much of this drop comes from apex broadening versus residual noise or sample features. In practice, checking whether peak reconstructed heights fall well below measured maxima (Section 2.1) flags potential apex broadening, and comparing masked BTR with differentiable BTR is advisable whenever accurate peak heights are critical.

One way to avoid masking-induced apex broadening while keeping the method tuning-free is to use paired trace and retrace images following the Noise2Noise principle [10, 13]. If the two scan directions carry independent noise and are corrected for lateral registration and feedback lag, a candidate tip can reconstruct and re-dilate the unmasked trace image and be evaluated against the retrace image. At matched levels of ghost suppression, comparing the resulting particle heights with masked BTR would directly isolate how much height loss arises from pixel masking. Even with single-channel images, masked BTR takes only the flattened frames and tip grid size as input, making blind tip reconstruction and deconvolution straightforward to apply to experimental AFM data.

## CRediT authorship contribution statement

**Yasuhiro Matsunaga:** Conceptualization, Methodology, Software, Formal analysis, Investigation, Visualization, Writing – original draft, Writing – review & editing, Funding acquisition. **Shunsuke Shiga:** Formal analysis, Writing – review & editing. **Noriyuki Kodera:** Conceptualization, Investigation, Resources, Writing – review & editing. **Ryota Maejima:** Methodology, Writing – review & editing. **Kazuyuki Nakamura:** Methodology, Writing – review & editing.

## Funding

This work was supported by JST NBDC MDDB-AI hub [grant number JPMJND2603], JST ARiSE [grant number JPMJAR2608], and the RIKEN TRIP initiative (AGIS). The funding sources had no involvement in the study design, in the collection, analysis, or interpretation of data, in the writing of the report, or in the decision to submit the article for publication.

## Declaration of competing interest

Yasuhiro Matsunaga is a scientific advisor to Epsilon Molecular Engineering, Inc. The other authors declare that they have no known competing financial interests or personal relationships that could have appeared to influence the work reported in this paper.

## Data availability

Masked BTR, differentiable BTR, and the synthetic double-tip dataset are publicly available at https://github.com/matsunagalab/ColabBTR. The synthetic benchmark datasets, the implementation of original BTR, and scripts for the benchmark analyses are archived on Zenodo at https://doi.org/10.5281/zenodo.25115512. The two experimental high-speed AFM movies are part of ongoing experimental studies and are not included in the archive. They are available from Noriyuki Kodera upon reasonable request.

### Declaration of generative AI and AI-assisted technologies in the manuscript preparation process

During the preparation of this work the authors used Claude (Anthropic), Codex (OpenAI), and Gemini (Google) to write and verify analysis and plotting scripts and to draft and edit the manuscript text. No image in the figures was generated or altered by generative AI. After using these tools, the authors reviewed and edited the content as needed and take full responsibility for the content of the published article.

## Appendix A. Additional analyses

**Table A.1:**
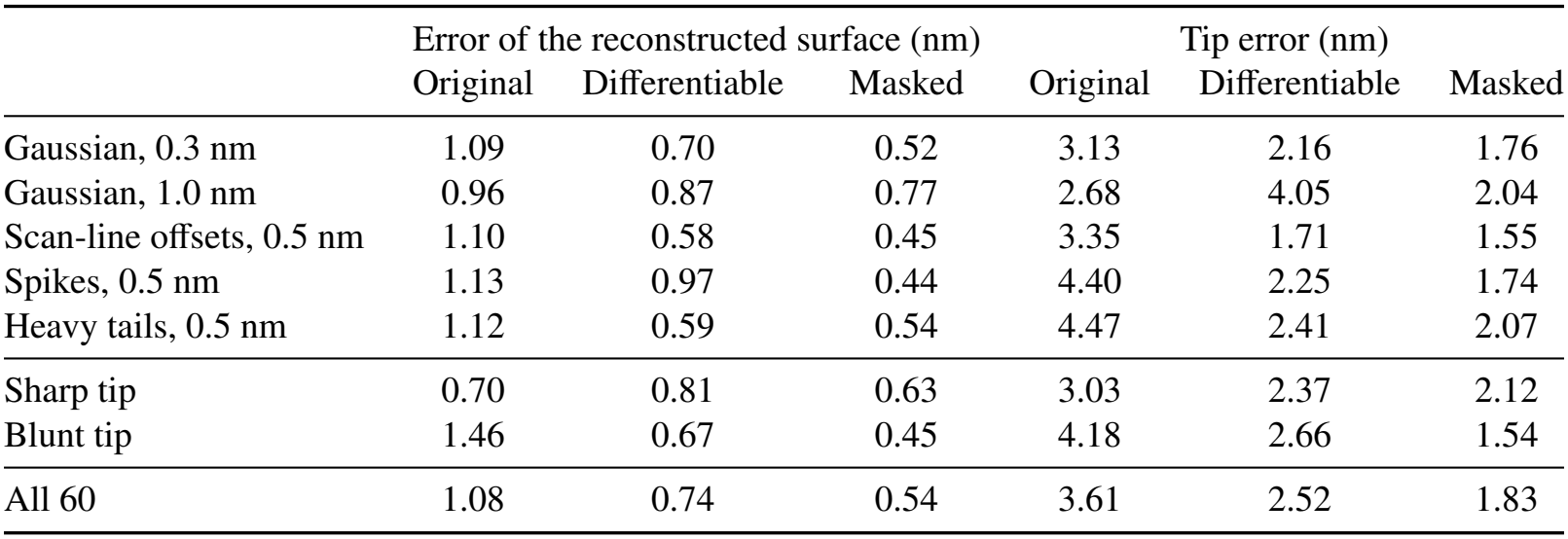
Breakdown of the 60 synthetic single-tip conditions by noise model and ground-truth tip geometry (group means). Original BTR used a threshold of 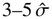, and differentiable BTR used the one-standard-error rule to select λ.

|  | Error of the reconstructed surface (nm) |  |  | Tip error (nm) |  |  |
|  | Original | Differentiable | Masked | Original | Differentiable | Masked |
|---|---|---|---|---|---|---|
| Gaussian, 0.3 nm | 1.09 | 0.70 | 0.52 | 3.13 | 2.16 | 1.76 |
| Gaussian, 1.0 nm | 0.96 | 0.87 | 0.77 | 2.68 | 4.05 | 2.04 |
| Scan-line offsets, 0.5 nm | 1.10 | 0.58 | 0.45 | 3.35 | 1.71 | 1.55 |
| Spikes, 0.5 nm | 1.13 | 0.97 | 0.44 | 4.40 | 2.25 | 1.74 |
| Heavy tails, 0.5 nm | 1.12 | 0.59 | 0.54 | 4.47 | 2.41 | 2.07 |
| Sharp tip | 0.70 | 0.81 | 0.63 | 3.03 | 2.37 | 2.12 |
| Blunt tip | 1.46 | 0.67 | 0.45 | 4.18 | 2.66 | 1.54 |
| All 60 | 1.08 | 0.74 | 0.54 | 3.61 | 2.52 | 1.83 |

### Appendix A.1. Parameter sensitivity of existing methods

In Table A.1 and Fig. A.1a, tip error is the RMS height difference from the true tip at the best lateral shift, evaluated over tip pixels whose depth below the apex lies within the median molecule height. For differentiable BTR under Gaussian noise (Fig. A.1a,b), tip error was lowest at λ = 0 for σ = 0.3 nm and at λ = 0.01 for σ = 1.0 nm. Surface error was lowest at λ = 0 for both levels (Fig. A.1b) because overly sharp tips distort noise-free images less severely than the overly flat tips produced at large λ.

For original BTR on the 60 conditions, mean surface error fell substantially only above the recommended 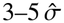 range (Fig. A.1c), and using the modified contact-admissibility test of Tian *et al*. [7] did not reduce the error. Neither test resolved the double tip at any threshold (minimum error 0.87 nm vs. 0.13 nm for masked BTR, Fig. A.1d). Selecting the threshold with the tip-volume slope rule [7] gave 0.65 nm on the 60 conditions and 0.95 nm on the double tip.

### Appendix A.2. Apex width and surface detail

For an apex at the origin, *P*(0, 0) = 0 enforces *S* _r_(*x, y*) ≤ *I*(*x, y*) in Eq. (2). Masking *I*(*x, y*) removes this bound. If −*P*(*u, v*) grows large even one pixel from the apex, neighboring bounds can leave a spurious upward spike beneath the masked pixel (as in the upper row of Fig. 1a). Because this spike’s height varies with local slope, centering in Eq. (4) does not remove it.

Let *B* be a flat, symmetric 3 × 3 square of height zero, so dilating *P* by *B* widens each peak by one pixel on each side. Away from borders, associativity of dilation and erosion gives

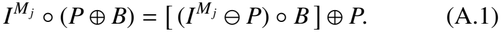

Thus, using *P* ⊕ *B* opens the reconstructed surface by *B* before dilating again with *P*, suppressing single-pixel spikes at masked positions while smoothing genuine features narrower than *B*.

To test when this trade-off favors a wider apex, we evaluated Eq. (4) (averaged over all eight mask groups and frames) on noise-free scans using two fixed candidates: the true tip and its 3 × 3 dilation. On smooth Gaussian particles (the 56-frame dataset of Table A.2 at a cone slope of 1.2 nm per pixel), widening reduced the loss from 0.028 to 0.006 nm^2^. To vary surface detail while holding the tip fixed, the 100 protein surfaces from Fig. 2a were smoothed over square windows (with boundary reflection) before simulating noise-free scans with the original double tip. The true tip gave the lower loss on the original and 3 × 3 averaged surfaces, whereas 5 × 5 or 9 × 9 averaging favored the wider tip (Table A.3). Comparing two widths illustrates this trade-off rather than identifying the optimum.

We also fitted masked BTR to Gaussian particle images with 0.26 nm white noise across four cone slopes (Table A.2). At 1.2 nm per pixel, 2 pixels of the true tip lay within 0.35 nm in height of the maximum, whereas the fitted tip had 22 such pixels and retained 63% of the true surface height (vs. 93% for the true tip). At 0.15 nm per pixel, where the true tip already spanned 22 near-apex pixels, masked BTR retained 91% of the true height, compared with 86% for the true tip.

### Appendix A.3. Particle heights on mica

Each measured mica frame was averaged over 3 × 3 pixels, and local maxima above 2.5 nm were detected in 9×9 neighborhoods within interior coordinates 26 ≤ *x* < 70 and 8 ≤ *y* < 92 (zero-based). Peaks with heights above 1 nm in the region 8– 20 pixels to the left (within three rows) were excluded so that ghost peaks were not selected as primary particles. Each remaining 9 × 9 patch was correlated with patches 8–20 pixels to its right (within three rows), keeping pairs with Pearson correlation above 0.7 and horizontal shift 13–16 pixels.

As in Fig. 4c,e, each reconstruction was shifted by the negative of its tip apex offset, then tested with global integer shifts up to two pixels per axis. Using the maximum 3 × 3 averaged height inside a 5 × 5 window around each measured center, we chose the shift maximizing the median reconstructed-to-measured height ratio. Aligning instead to the peak of the mean 11 × 11 patch around all measured centers gave the same median ratios to the nearest percentage point (60% for masked BTR, 83% for differentiable BTR, and 100% for original BTR).

**Figure A.1:**
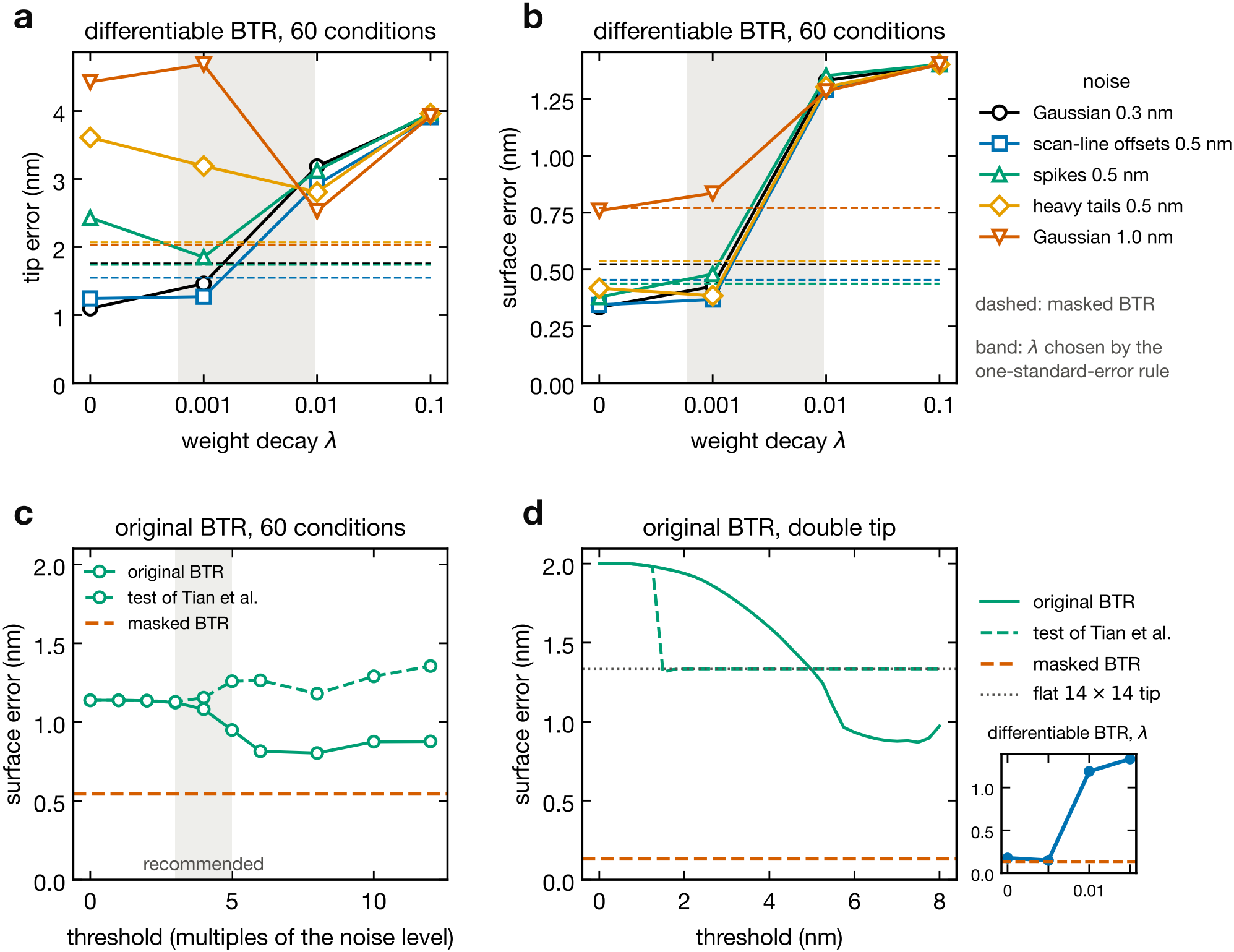
Parameter sensitivity of existing BTR methods. (a) Tip error and (b) reconstructed surface error across the 60 single-tip conditions. Solid lines show differentiable BTR versus weight decay λ (mean over 12 conditions per noise setting, with λ = 0 on the left). Dashed lines show masked BTR, and gray bands span the λ values selected by the one-standard-error rule. (c) Surface error of original BTR across the 60 conditions versus threshold (in multiples of the estimated noise level 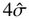) for the admissibility tests of Villarrubia [4] and Tian *et al*. [7], with the recommended 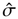 range shaded. (d) Surface error of original BTR on the synthetic double tip versus threshold in nm. The dotted line shows erosion with a flat 14 × 14 tip (*P* = 0), and the inset shows differentiable BTR versus λ.

**Table A.2:** Effect of tip-apex sharpness on masked BTR for smooth particles. Synthetic movies (56 frames of 100 × 100 pixels at 2 nm per pixel) show Gaussian particles 3–5 nm tall (full width at half maximum 16–28 nm) imaged by a double-cone tip (peaks 32 nm apart, secondary peak 0.25 nm lower) with 0.26 nm white noise. Cone slope is the tip depth one pixel from the apex. Near-apex pixels count tip pixels within 0.35 nm in height of the main apex across both peaks. Height retained is the ratio of reconstructed (3 × 3 averaged) to true surface height, taken as the median over pixels where the true surface exceeds 2.5 nm.

|  | Near-apex pixels |  | Height retained |  |
| Cone slope (nm per pixel) | Masked BTR | True tip | Masked BTR | True tip |
|---|---|---|---|---|
| 1.2 | 22 | 2 | 0.63 | 0.93 |
| 0.6 | 21 | 2 | 0.66 | 0.89 |
| 0.3 | 17 | 6 | 0.81 | 0.85 |
| 0.15 | 36 | 22 | 0.91 | 0.86 |

**Table A.3:** Masked-pixel loss (nm^2^) for two fixed candidate tips (the true double tip and its 3 × 3 dilation) evaluated on noise-free scans of the 100 protein surfaces from Fig. 2a after spatial averaging.

| Surface averaging window | True tip | Widened tip |
|---|---|---|
| None | 0.0682 | 0.6817 |
| 3 × 3 pixels | 0.0424 | 0.1836 |
| 5 × 5 pixels | 0.0406 | 0.0168 |
| 9 × 9 pixels | 0.0385 | 0.0005 |

## Notes

https://doi.org/10.5281/zenodo.25115512

https://github.com/matsunagalab/ColabBTR

### Competing Interest Statement

Yasuhiro Matsunaga serves as an unpaid scientific advisor to Epsilon Molecular Engineering, Inc. The other authors declare no competing interests. Apart from the public and institutional support disclosed in the Funding section, neither the authors nor their institutions received payments or services in the past 36 months from any third party that could be perceived to influence this work.

## References

[1] G. Binnig, C. F. Quate, C. Gerber, Atomic force microscope, Physical Review Letters 56 (9) (1986) 930–933. doi:10.1103/PhysRevLett.56.930.

[2] D. Keller, Reconstruction of STM and AFM images distorted by finite-size tips, Surface Science 253 (1-3) (1991) 353–364. doi:10.1016/0039-6028(91)90606-S.

[3] D. J. Keller, F. S. Franke, Envelope reconstruction of probe microscope images, Surface Science 294 (3) (1993) 409–419. doi:10.1016/0039-6028(93)90126-5.

[4] J. S. Villarrubia, Algorithms for scanned probe microscope image simulation, surface reconstruction, and tip estimation, Journal of Research of the National Institute of Standards and Technology 102 (4) (1997) 425–454. doi:10.6028/jres.102.030.

[5] L. S. Dongmo, J. S. Villarrubia, S. N. Jones, T. B. Renegar, M. T. Postek, J. F. Song, Experimental test of blind tip reconstruction for scanning probe microscopy, Ultramicroscopy 85 (3) (2000) 141–153. doi:10.1016/S0304-3991(00)00051-6.

[6] Y. Matsunaga, S. Fuchigami, T. Ogane, S. Takada, End-to-end differentiable blind tip reconstruction for noisy atomic force microscopy images, Scientific Reports 13 (1) (2023) 129. doi:10.1038/s41598-022-27057-2.

[7] F. Tian, X. Qian, J. S. Villarrubia, Blind estimation of general tip shape in AFM imaging, Ultramicroscopy 109 (1) (2008) 44–53. doi:10.1016/j.ultramic.2008.08.002.

[8] E. E. Flater, G. E. Zacharakis-Jutz, B. G. Dumba, I. A. White, C. A. Clifford, Towards easy and reliable AFM tip shape determination using blind tip reconstruction, Ultramicroscopy 146 (2014) 130–143. doi:10.1016/j.ultramic.2013.06.022.

[9] G. Jóźwiak, A. Henrykowski, A. Masalska, T. Gotszalk, Regularization mechanism in blind tip reconstruction procedure, Ultramicroscopy 118 (2012) 1–10. doi:10.1016/j.ultramic.2012.04.013.

[10] J. Lehtinen, J. Munkberg, J. Hasselgren, S. Laine, T. Karras, M. Aittala, T. Aila, Noise2Noise: Learning image restoration without clean data, in: Proceedings of the 35th International Conference on Machine Learning, Vol. 80 of Proceedings of Machine Learning Research, PMLR, 2018, pp. 2965–2974. URL https://proceedings.mlr.press/v80/lehtinen18a.html

[11] A. Krull, T.-O. Buchholz, F. Jug, Noise2Void -learning denoising from single noisy images, in: 2019 IEEE/CVF Conference on Computer Vision and Pattern Recognition (CVPR), IEEE, 2019, pp. 2124–2132. doi:10.1109/cvpr.2019.00223.

[12] J. Batson, L. Royer, Noise2Self: Blind denoising by self-supervision, in: Proceedings of the 36th International Conference on Machine Learning, Vol. 97 of Proceedings of Machine Learning Research, PMLR, 2019, pp. 524–533. URL https://proceedings.mlr.press/v97/batson19a.html

[13] S. Pan, S. Scheuring, Self-supervised image denoising and restoration method for atomic force microscopy, Nature Communications 17 (1) (2026) 9955. doi:10.1038/s41467-026-76973-8.

[14] T. Ando, T. Uchihashi, T. Fukuma, High-speed atomic force microscopy for nano-visualization of dynamic biomolecular processes, Progress in Surface Science 83 (7-9) (2008) 337–437. doi:10.1016/j.progsurf.2008.09.001.

[15] N. Kodera, D. Yamamoto, R. Ishikawa, T. Ando, Video imaging of walking myosin V by high-speed atomic force microscopy, Nature 468 (7320) (2010) 72–76. doi:10.1038/nature09450.

[16] I. Loshchilov, F. Hutter, Decoupled weight decay regularization, in: 7th International Conference on Learning Representations (ICLR), 2019. URL https://openreview.net/forum?id=Bkg6RiCqY7

[17] D. P. Kingma, J. Ba, Adam: A method for stochastic optimization, in: 3rd International Conference on Learning Representations (ICLR), 2015. URL https://arxiv.org/abs/1412.6980

[18] J. Immerkær, Fast noise variance estimation, Computer Vision and Image Understanding 64 (2) (1996) 300–302. doi:10.1006/cviu.1996.0060.

[19] Y. Saijo-Hamano, K. Imada, T. Minamino, M. Kihara, M. Shimada, A. Kitao, K. Namba, Structure of the cytoplasmic domain of FlhA and implication for flagellar type III protein export, Molecular Microbiology 76 (1) (2010) 260–268. doi:10.1111/j.1365-2958.2010.07097.x.

[20] C.-D. Hsiao, Y.-J. Sun, J. Rose, B.-C. Wang, The crystal structure of glutamine-binding protein from Escherichia coli, Journal of Molecular Biology 262 (2) (1996) 225–242. doi:10.1006/jmbi.1996.0509.

[21] U. Baumann, M. Bauer, S. Létoffé, P. Delepelaire, C. Wandersman, Crystal structure of a complex between Serratia marcescens metallo-protease and an inhibitor from Erwinia chrysanthemi, Journal of Molecular Biology 248 (3) (1995) 653–661. doi:10.1006/jmbi.1995.0249.

[22] M. A. Fischler, R. C. Bolles, Random sample consensus: a paradigm for model fitting with applications to image analysis and automated cartography, Communications of the ACM 24 (6) (1981) 381–395. doi:10.1145/358669.358692.

